# Elucidation of a Novel Bat Hamaparvovirus in North America

**DOI:** 10.64898/2026.12.10.773006

**Authors:** Andra Buchan, Robert D. Bradley, Cody W. Thompson, Michael V. Cove, Kelly Speer, Richard Allen White

## Abstract

Bats provide both the reservoir and vector of transmission for thousands of novel RNA and DNA viruses including many that have pandemic potential in humans. Parvoviruses in humans cause mild flu-like symptoms with respiratory disease often in children. Often they are overlooked as causes of ‘common cold’ but this group is an ongoing emerging human pathogen. During routine RNAseq of *Eptesicus fuscus* immune tissues (i.e., thymus, bone marrow, and blood), we recovered a novel *Hamaparvovirus* collected from Dawes County, Nebraska. We reconstructed a complete genome which we have named tentatively *Eptesicus fuscus* chaphamaparvovirus-1 (EfuChap-1), with a length of 3,689 bp, with G+C 37.6%, and the genome contains three protein coding genes which are a hypothetical protein, capsid (VP1), and nonstructural protein 1 (NS1). EfuChap-1 is Baltimore class II ssDNA (+) virus that has active transcription within the thymus, bone marrow, and blood. Further isolation and infection studies are needed to provide tropism, host range, and clinical symptoms in bats and other mammals. The prevalence and emergence of *Hamaparvovirinae* in bats, including evidence of active transcription within their tissues, warrants further study of this viral group.

## Introduction

Parvoviruses (family *Parvoviridae*) are single-stranded linear DNA viruses approximately 4-6 Kbp in length (1). Parvoviruses infect animals and can be divided into subfamilies based on host range (1). Historically, these two primary subfamilies were *Parvovirinae* and *Densovirinae*, infecting vertebrates and invertebrates respectively (1). In 2020, the subfamily Hamaparvovirinae was added, with viruses in this subfamily most notably characterized by the lack of the PLA2 domain within their viral protein (VP) (2). Viruses under *Hamaparvovirinae* have a uniquely large host range, infecting both vertebrates and invertebrates (2).

Bats (order Chiroptera) are prominent viral reservoirs, comprising more than 20% of all mammals (3). Bats have historically served as valuable reservoirs for the metagenomic discovery of novel parvoviruses due to their diversity of diets among species (4-7). The identification of Hamaparvovirinae members remains limited in bats, and have only been recovered metagenomically (5-7).

## Results & Discussion

We identified a novel species of parvovirus of the subfamily *Hamaparvovirinae* within bone marrow (BM), thymus, and blood RNAseq from an *Eptesicus fuscus* collected in Dawes County, Nebraska, indicating active viral transcription within all of these organs. This virus has a genome length of 3,689 bp and a GC content of 37.76%. Bulk RNA was collected from these three organs in an *E. fuscus* specimen and a reference transcriptome was assembled from all organs. The reference transcriptome was annotated, and the annotated contig corresponding to the annotated viral genes was extracted. BLAST of the NS1 protein was used to obtain nearest neighbors. Our maximum likelihood phylogeny of the NS1 protein places the *E. fuscus Chaphamaparvovirus* in a clade of bat chaphamaparvoviruses (**Figure 1A**).

**Figure 1.**
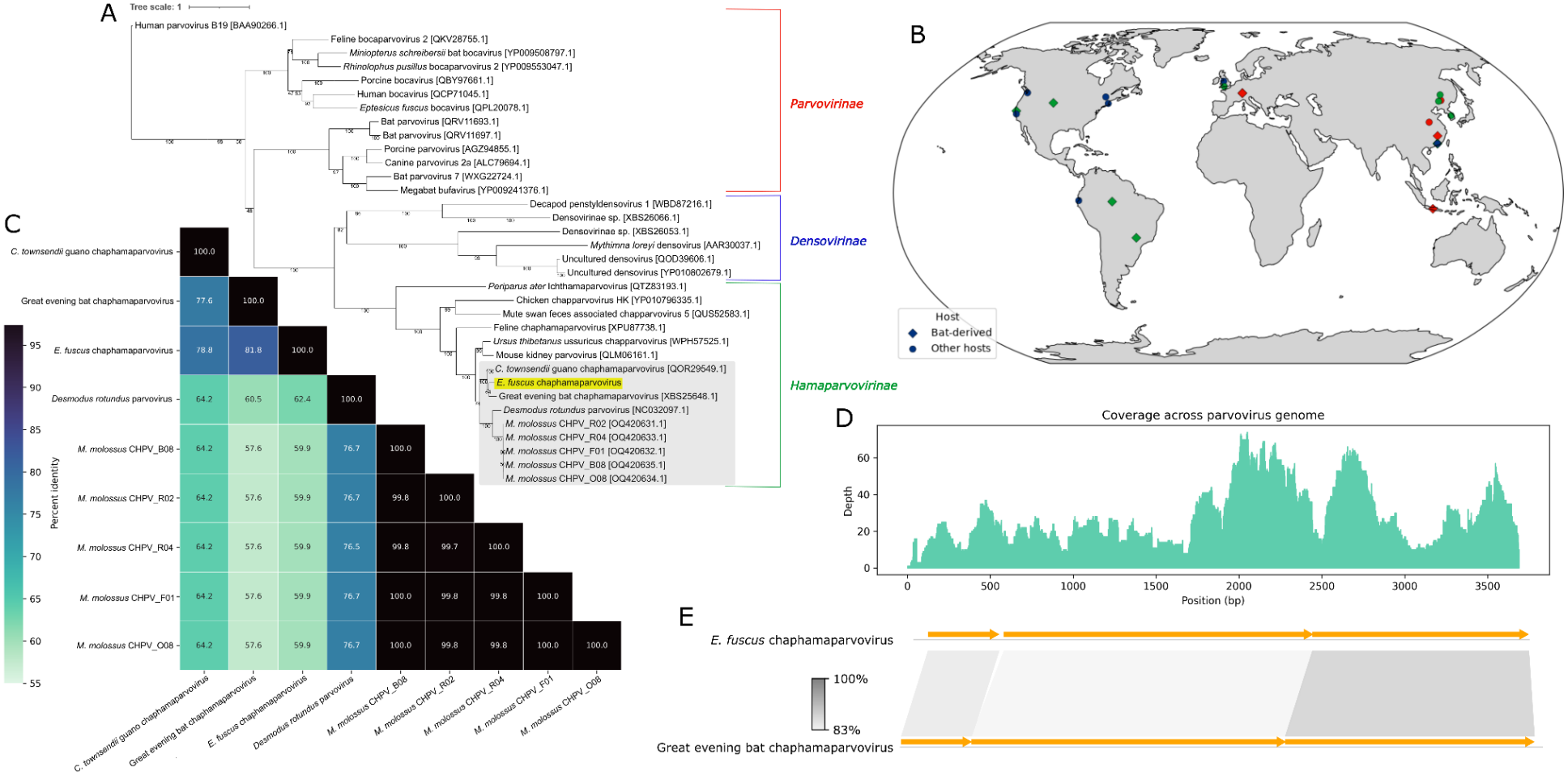
A) Maximum likelihood tree of NS1 proteins of parvoviruses spanning subfamilies *Densovirinae, Parvovirinae*, and *Hamaparvovirinae*. B) Map of sampling locations of all samples in Figure 1A. Colors of the points on the map correspond to the colors of the subfamilies on the righthand side of figure 1A. C) AAI of NS1 regions of sequences in *E. fuscus Chaphamaparvovirus* clade, highlighted in grey in figure 1A. D) Sequencing coverage and depth of *E. fuscus Chaphamaparvovirus* in all pooled RNA samples (BM, thymus, blood) from collected *E. fuscus* specimen 12039. E) Linear synteny plot of *E. fuscus chaphamaparvovirus* and its nearest neighbor, great evening bat Hamaparvovirus (PP793347.1).

The average amino identity (AAI) of the NS1 protein reveals that the *E. fuscus* shares approximately 81.8% AAI of its nonstructural protein 1 (NS1) with a parvovirus found in a great evening bat in China (PP793347.1) (Figure 1C) (7), with 85% AAI between NS1s constituting an intra-species relationship according to ICTV’s intra-species demarcation guidelines.This indicates that the *E. fuscus Chaphamaparvovirus* is a novel species within the *Chaphamaparvovirus* genus. Its other nearest neighbor (MT734803.1) arose from guano samples from a *Corynothinus townsendii* roost in Northern California. All other viruses in the bat *Chaphamaparvovirus* clade were identified metagenomically in stool samples or nasopharyngeal samples, or isolated genomically in kidney, liver, and spleen samples. Our *E. fuscus* chaphamaparvovirus, having been recovered from RNA, is shown to exhibit active transcription within *E. fuscus*. This is the first time, to the best of our knowledge, that a *Chaphamaparvovirus* has exhibited active transcription within a bat.

Little is known about the cell tropism of *Hamaparvovirinae*. There is no previously documented evidence of active *Hamaparvovirinae* replication in bone marrow or thymus, and further studies are needed to understand the mechanisms of *Hamaparvovirinae* infection without the use of a PLA2 domain. Animals infected with *Chaphamaparvovirus* are known to exhibit clinical symptoms of infection, such as cats infected with feline Chaphamaparvoviruses showing signs of gastrointestinal disease such as vomiting and diarrhea (8), and mice infected with murine kidney parvovirus showing nephropathy (9). The prominence of chaphamaparvoviruses in bats worldwide suggest they provide a reservoir for such viruses but further study is needed on their distribution globally.

## Conclusion

Our study reveals not only a novel *Chaphamaparvovirus* species, but provides the first documented evidence of active transcription in immune tissues of a *Hamaparvovirus* in a bat. Little is known about the pathology in bats, if any, upon infection with these viruses. In addition, due to the vast majority of parvoviruses being uncovered metagenomically, it is unknown how Chaphamaparvoviruses transmit between species. Further research is needed to solve these questions and to evaluate the spillover potential between species of bats and from bats to humans.

## Methods

### Sampling

Bats were collected in Fort Robinson State Park, Dawes, Nebraska. Bats were collected using mist nets and humanely euthanized. Tissue samples were taken immediately after euthanasia and flash frozen in liquid nitrogen. All wild-caught specimens and associated tissue samples are deposited at the Texas Tech University Museum and the UMMZ (see specimens examined). All fieldwork followed IACUC protocol PRO00011775.

### Tissue Bulk RNA Extraction and Sequencing

Total RNA was extracted using the Quick-RNA kit (Zymo Research). Prior to extraction, samples were mechanically disrupted by bead beating using the FastPrep 24, a Zymo Research instrument to ensure efficient homogenization of the material and release of nucleic acids from the tissue or cellular matrix. Following homogenization, RNA purification was carried out according to the manufacturer’s protocol. After extraction, RNA samples were processed for ribosomal RNA depletion and library construction. Libraries were prepared using the Watchmaker Genomics RNA-seq kit in combination with Polaris rRNA depletion. Depletion was performed using the standard M/R/H probe set, which is designed to target abundant ribosomal RNA species and thereby enrich the remaining RNA fraction for more informative transcriptomic analysis.

Final library quality was confirmed using the Agilent TapeStation D5000 to assess fragment size distribution, with an expected insert peak between approximately 250–350 bp. Library concentrations were quantified using the Qubit dsDNA High Sensitivity (HS) Assay Kit, and libraries were normalized and pooled in equimolar ratios prior to sequencing. Pooled libraries were sequenced on the Illumina NovaSeq X Series instrument using one lane of a 25B flow cell with paired-end 100 bp reads (2×100 bp). The 25B flow cell configuration was selected to achieve high throughput, targeting approximately 65 million clusters (130 million reads) per sample to ensure sufficient depth.

RNA concentration was measured using the Qubit RNA Assay Kit on a Qubit Fluorometer (ThermoFisher Scientific). RNA integrity was evaluated using the Agilent TapeStation system with RNA ScreenTape assays (Agilent Technologies), generating RNA Integrity Number (RIN) scores and DV200 quantification for each sample. RIN scores were used to determine fragmentation requirements. Libraries were constructed from total RNA using the Watchmaker RNA Library Prep with Polaris Depletion Kit (Watchmaker Genomics), following the manufacturer’s recommended protocol. For this method, probes are hybridized to ribosomal RNA, and the hybridized RNA is enzymatically digested. Probes are then digested. A SPRI bead cleanup is then performed to remove digested RNA, probes, and buffers needed for the depletion step. RNA was then fragmented using enzymatic fragmentation, followed by first- and second-strand cDNA synthesis.

Double-stranded cDNA underwent 3’ adenylation prior to ligation of stubby adapters. Ligated libraries were amplified by PCR using indexed adapters, enabling sample multiplexing and downstream deconvolution. Final library quality was confirmed using the Agilent TapeStation D5000 to assess fragment size distribution, with an expected insert peak between approximately 250–350 bp. Library concentrations were quantified using the Qubit dsDNA High Sensitivity (HS) Assay Kit, and libraries were normalized and pooled in equimolar ratios prior to sequencing. Pooled libraries were sequenced on the Illumina NovaSeq X Series instrument using one lane of a 25B flow cell with paired-end 100 bp reads (2×100 bp). The 25B flow cell configuration was selected to achieve high throughput, targeting approximately 65 million clusters (130 million reads) per sample to ensure sufficient depth.

### Preprocessing, Assembly, and Annotation of Bulk RNA Transcriptome

Titan v1.0 (https://github.com/raw-lab/titan) was used to perform initial QC and trimming of raw RNA-seq paired-end reads. After Titan’s trim step, samples were mapped to a database of ribosomal RNA (rRNA) using BowTie2 v2.5.3 (10) locally against a custom dataset containing *E. fuscus* 5S, 18S, and 28S rRNA (XR_008557852.1, XR_008558676.1, and XR_008558677.1 for 5S, 18S, and 28S respectively), and the University of Michigan’s rrnDB v5.9 (11). All unmapped reads were extracted, and then co-assembled by tissue *de novo* using both rnaSPAdes v4.0.0 (12) and MEGAHIT v1.2.9 (13).

To generate a *de novo* reference transcriptome, contigs < 500 bps were filtered out of all rnaSPAdes and MEGAHIT tissue-specific assemblies. Assemblies from each assembler were combined and dereplicated with CD-HIT v4.8.1 (14) with an identity threshold of 1 for each tissue, producing tissue-specific transcriptomes. All tissue-specific transcriptomes were combined and dereplicated again with an identity threshold of 1 to create one *de novo* reference transcriptome. The transcriptome was annotated with MetaCerberus v1.4.0 (15) Fraggenescan with all databases.

### Parvovirus Analysis

*E. fuscus* chaphamaparvovirus was identified using MetaCerberus v1.4.0 VOG annotations. The corresponding contig annotated as the parvovirus was extracted and re-annotated with MetaCerberus v1.4.0. Great evening bat hamaparvovirus (PP793347.1) was also annotated. MetaCerberus-generated Genbank annotation files were used with PyGenomeViz v1.7 (https://github.com/moshi4/pyGenomeViz) pgv-mmseqs to create a synteny plot comparing the *E. fuscus* chaphamaparvovirus with the great evening bat hamaparvovirus.

The NS1 protein of *E. fuscus* chaphamaparvovirus was aligned globally to the NS1 proteins of its nearest neighbors determined by BLASTp (16) and multiple other parvoviruses spanning *Parvovirinae, Densovirinae*, and *Hamaparvovirinae* with MAFFT v7.525 (17). 1,000 iterations were used. A maximum likelihood tree was produced with IQ-TREE v3.1.4 (18) using 1,000 bootstraps. Average Amino Identity (AAI) of the NS1 protein for the bat chaphamaparvovirus clade was calculated using Ident and Sim within the Sequence Manipulation Suite (19) .

A map illustrating the locations of all parvoviruses present in the phylogenetic tree was produced with Cartopy v0.26.0 (https://github.com/scitools/cartopy). Coordinates were obtained from each parvovirus’s respective Genbank file if available. Unspecified coordinates were estimated using the sample’s geographic origin specified in the respective publications.

## Data availability

EfuChap-1 is publicly available on Genbank (accession number QB497802). Lastly, the complete genome, scripts, and supplementary data are posted on www.github.com/raw-lab/bat_parvo.

## Acknowledgements

We acknowledge University Research Computing and the College of Computing and Informatics at The University of North Carolina at Charlotte for computational and logistical support. This work was supported by NIH R15 BITE (Bat Immunology Training and Education) - an undergraduate experiential program for developing the next generation of One Health scientists (1R15AI180994-01) and the UNC Charlotte Department of Bioinformatics and Genomics start-up package from the North Carolina Research Campus in Kannapolis, NC.

